# Integrated Multi-Omics Reveals the Early Molecular Interplay Between Injury and Repair Following Liver Transplantation

**DOI:** 10.64898/2026.12.06.768993

**Authors:** Alka Rani, Qiang Zeng, Minh H. Tran, Colby L. Parris, Vijay Subramanian, Carlos Esquivel, Jinzhuang Dou, Lily Fu, Kiran Dhanireddy, Ruisheng Liu, Lei Wang

## Abstract

Liver transplantation (LT) is the definitive treatment for end-stage liver disease; however, ischemia-reperfusion injury (IRI) remains one of the major causes of early graft dysfunction and reduced graft survival rates after LT. How inflammatory, metabolic, and reparative programs are coordinated across multiple molecular layers during early graft injury remains poorly understood. In this study, we used a syngeneic orthotopic liver transplantation (OLT) mouse model and integrated transcriptomic, proteomic, lipidomic, and metabolomic profiling through multi-omics factor analysis (MOFA) to comprehensively characterize the multilayered molecular landscape of injury and repair initiation during the acute phase (24 h post-transplantation). Compared to sham-operated mice, OLT recipients exhibited marked liver injury, as evidenced by significantly elevated plasma alanine aminotransferase (ALT) and aspartate aminotransferase (AST) levels, accompanied by extensive hepatocellular necrosis and apoptosis. MOFA identified 1,385 transcriptomic, 574 proteomic, 817 lipidomic, and 37 metabolomic features that were significantly altered in the liver grafts following OLT. Integrated pathway analysis demonstrated robust activation of acute-phase response, leukocyte migration, wound healing, coagulation, and neutrophil recruitment, and downregulated pathways of steroid, bile acid, hormone, and fatty acid metabolism in the liver grafts compared to the sham group. Cytokine array profiling of liver grafts further demonstrated the increased expression of immunomodulatory molecules associated with tissue damage and repair. Cytokine array profiling of liver grafts further demonstrated the increased expression of immunomodulatory molecules associated with tissue damage and repair. Collectively, these MOFA uncovered an early molecular imbalance characterized by predominant inflammatory and tissue injury responses, widespread metabolic suppression, and concurrent initiation of reparative programs, underscoring the critical influence of IRI on LT. These findings provide a comprehensive molecular framework for understanding interplay between graft injury and repair and identifying potential therapeutic targets to restore metabolic homeostasis, promote graft recovery, and improve LT outcomes.

## INTRODUCTION

Liver transplant (LT) is a life-saving treatment for patients with end-stage liver disease or acute liver failure; however, long-term graft survival remains hindered by significant challenges, notably ischemia-reperfusion injury (IRI) and immune rejection. ^1^ Globally, the World Health Organization (WHO) estimates that liver disease is responsible for approximately 2 million deaths annually, further emphasizing the critical role of LT in saving lives. ^2^ Ongoing advancements in medical research aim to enhance the success rates of transplantation procedures, thereby effectively addressing global challenges associated with liver diseases.

Despite advancements in surgical techniques and immunosuppressive therapies, IRI remains a significant complication that adversely affects graft viability and patient outcomes. This injury occurs when blood flow is re-established to the liver following a period of ischemia, initiating a series of molecular events that impair graft function. ^3^ IRI, an unavoidable event during transplantation, is one of the major contributors to early allograft dysfunction and graft failure. It is initiated by direct cellular damage involving impaired microcirculation, oxidative stress, metabolic disruption, and mitochondrial compromise, which escalates into a damaging inflammatory cascade within the critical first 24 h post-transplantation, shaping both immediate and long-term graft outcomes. ^4^ Current clinical monitoring methods, which rely on nonspecific biochemical markers and invasive histopathology, are inadequate for predicting the molecular events underlying graft injury and repair. Understanding the underlying mechanisms of IRI is essential for developing effective therapeutic interventions to improve graft preservation, promote functional recovery, and improve transplantation outcomes.

Multi-omics technologies combined with advanced bioinformatics analyses have emerged as powerful approaches for comprehensively characterizing complex biological systems and elucidating the molecular mechanisms underlying health and disease. However, very few omics studies have been conducted in the LT rodent model due to the complexity of the procedure and the high level of surgical expertise required. Moreover, previous studies have used earlier-generation omics technologies with limited analytical depth and detection capacity. ^3^

Although conventional IRI models have provided important mechanistic insights, they do not fully recapitulate the complex pathophysiological processes of LT, including donor organ procurement, prolonged cold preservation, surgical implantation, and early graft adaptation in addition to IRI. ^5^ Due to the limitations of human studies and their inherent confounding factors, syngeneic rodent LT models provide a unique platform to dissect and characterize the impact of IRI on the early graft microenvironment, assess graft health, and define the molecular mechanisms governing graft injury, inflammation, and recovery after reperfusion.

Therefore, this study integrated transcriptomic, proteomic, lipidomic, and metabolomic analyses to comprehensively characterize the molecular landscape of graft injury and repair at the critical 24-hour time point in a syngeneic mouse orthotopic liver transplantation (OLT) model. This strategy allows for an in-depth analysis of the complex interactions involved in early graft injury and recovery, providing a foundation for developing targeted therapeutic strategies to improve liver graft outcomes.

## METHODS

The primary objective of this study was to comprehensively characterize the molecular landscape of liver grafts 24 h postoperatively. The specific aims of this study were to (1) quantify the extent of histological injury and correlate it with plasma markers; (2) identify differentially expressed genes, proteins, lipids, and metabolites and associated biological pathways; (3) determine dominant feature correlations; (4) assess the balance between pro-inflammatory and pro-resolving lipid mediators; and (5) characterize cytokine expression patterns associated with early graft response.

### Animals

This study was approved by the Institutional Animal Care and Use Committee of the University of South Florida (IACUC protocol number: IS00012576) and adhered to the guidelines of the National Institutes of Health Guide for the Care and Use of Laboratory Animals. Male C57BL/6J mice, 12 weeks old, were purchased from Jackson Laboratory (Indianapolis, IN, USA) and housed in a 12:12h light-dark cycle temperature-controlled room with ad libitum access to water and food. Mice were randomly assigned to the sham or OLT group. Within the OLT group, mice were randomly assigned as donors or recipients.

### Orthotropic liver transplantation

Mouse liver grafts from syngeneic donors were transplanted into recipients as previously described. ^6^ Briefly, during donor liver mobilization, 100 units of heparin was administered via the portal vein, which was then transected. The graft was perfused via the inferior vena cava (IVC) with 5 mL cold (0-4°C) HTK solution and then removed and preserved in HTK solution at 0-4°C. A cuff was applied to the donor portal vein on the back table to facilitate subsequent anastomosis. After the recipient liver was removed, the donor graft was implanted into the abdominal cavity of the recipient animal. The suprahepatic infrahepatic vena cava (SHIVC) was anastomosed to the recipient vessels using continuous 10-0 sutures. The portal vein (PV) was anastomosed using the cuff technique, and the SHIVC and PV were unclamped to terminate the anhepatic phase of surgery. Infrahepatic vena cava anastomosis was promptly completed as a SHIVC. Biliary tract reconstruction was performed using end-to-end anastomosis of the common bile duct over stents. Tissue and blood samples were collected 24 h after OLT. The sham group also underwent similar procedures and time courses, except for OLT.

### Blood chemistry analysis

Blood was collected retro-orbitally into heparin-coated capillaries and centrifuged at 4°C to collect plasma 24 h post-OLT. Liver graft function was assessed by measuring plasma aspartate transaminase (AST), alanine aminotransferase (ALT), alkaline phosphatase (ALP), glucose, and total bilirubin levels using Antech Diagnostics (Orlando, FL, USA).

### Histological analysis

Liver specimens were fixed in 4% paraformaldehyde and embedded in paraffin blocks. ^7^ The blocks were cut into 4 μm slices and stained with hematoxylin and eosin (H&E). The pathological features of liver injury, including hepatocellular necrosis, submassive necrosis, apoptosis, subendothelial hemorrhage, loose connective tissue, and microvesicular steatosis, were annotated for a set of training data in QuPath software, and a model was created to quantify the percentage of the injured area in each sample based on five randomly selected 20× fields of view. ^8^

Hepatocyte cell death was assessed by Terminal dUTP Nick-End Labeling (TUNEL) staining with the *in-situ* Cell Death Detection Kit (Roche, US) according to the manufacturer’s instructions. TUNEL-positive cells/nuclei were quantified as the percentage of TUNEL and DAPI double-positive cells relative to the total number of cells. For the statistical analysis of histological images, five fields at 10X magnification of each specimen were randomly imaged with a microscope (Zeiss, US) and analyzed using QuPath software.

### Transcriptomics analysis

Total RNA was extracted from the biological samples and subjected to quality assessment using an Agilent 2100 Bioanalyzer to determine the RNA Integrity Number (RIN ≥ 5.0). A minimum of 200 ng of total RNA per sample was used as input for strand-specific library construction. Polyadenylated mRNA was enriched from total RNA via oligo(dT) magnetic bead-based poly(A) selection, fragmentation, and reverse transcription to generate first-strand cDNA. Second-strand synthesis incorporated deoxyuridine triphosphate (dUTP) to preserve the strand orientation. Library quality was verified by fragment size distribution analysis and quantification before sequencing. Paired-end sequencing (PE150) was performed on the Illumina NovaSeq X-Plus platform by Novogene with a minimum depth of 20 million read pairs per sample, achieving Q30 scores of ≥ 85% and an average error rate of 0.02%.

Raw sequencing data were processed using fastp for adapter trimming, quality filtering, and generation of Q20, Q30, and GC content values. Clean reads were aligned to the reference genome using HISAT2 (v2.2.1), a splice-aware aligner optimized for accurate mapping across exon–exon junctions, and the distribution of aligned reads across exonic, intronic, and intergenic regions was quantified. Gene-level read counts were generated using featureCounts (v2.0.1) and normalized to fragments per kilobase of transcript per million mapped reads (FPKM) to enable inter-sample comparison.

### Proteomic analysis

Untargeted proteomic LC-MS analysis was performed by extracting protein lysate from the liver homogenate and resuspending it in SDS-based lysis buffer (4% SDS, 100 mM Tris-HCl, pH 8.0, 10mM Tris(2-carboxyethyl) phosphine hydrochloride, and 40 mM chloroacetamide). The protein extract was boiled at 95°C for 10 min. Approximately 30 ng of protein lysate was processed using the S-Trap microcolumn digestion protocol. The peptides were loaded onto a trap column (PepMap C18; Thermo Scientific) and then separated using an analytical column (C18 ReproSil, 3.0 μm, Dr. Maisch GmbH), sequentially eluted using 0.1% formic acid in water; 0.1% formic acid in acetonitrile with a 220-min gradient. The digest was desalted using a C18-based StageTip, and peptides were analyzed using an Ultimate 3000 nanoLC system coupled to a Q Exactive mass spectrometer (Thermo Scientific). Full MS1 scans were acquired at 70,000, and MS2 scans were acquired at 17,500 resolutions. Data was processed using MaxQuant-Andromeda software suite (version 1.6.5.0) with searches against the UniProt mouse database (17,038 sequences), allowing two missed tryptic cleavages and the identification of common fixed and variable modifications of proteins. A 1% FDR was applied at both the peptide and protein levels, as described earlier ^9^

### Untargeted lipidomic analysis

Liver tissue samples (∼1-2 mg) were homogenized by sonication in 300 µL methanol containing 1 mM BHT and 500 µL water. Following the addition of 100 µL Promega lysis solution and 5 µL Avanti SPLASH internal standard, the samples were incubated at 4°C for 15 min. A modified Folch extraction was performed with 600 µL chloroform, followed by vigorous mixing, brief sonication, and overnight incubation at -20°C. After phase separation via centrifugation (5,000 rpm, 5 min), the lower organic layer was collected, and re-extraction was performed using 600 µL chloroform, 300 µL methanol, and 400 µL water. The combined extracts were dried under nitrogen and reconstituted in 100 µL methanol:chloroform (90:10, v/v). The total lipid concentration was determined using a sulfo-phospho-vanillin assay (SPVA) with a liver total lipid calibrant curve (0-2000 µg/mL). Samples were normalized to the total lipid content for downstream analysis.

The normalized extracts were analyzed by LC-IMS-MS/MS on a TIMS-TOF instrument preceded by an ESI tune mix and sodium formate calibration plug for mass and mobility recalibration. Lipid annotations were performed using Metaboscape 2026 using Lipid Annotator with rules-based matching against hierarchical spectral databases for [M+H]⁺, [M+NH₄]⁺, [M+Na]⁺, and [M+H-H₂O]⁺ adducts. All annotations were subsequently validated using Kendrick mass defect (KMD) plots (KMD(H) vs. m/z and retention time), and the inconsistent annotations were removed. Unannotated features were further evaluated using LIPID MAPS database to assign potential molecular formulas based on high-accuracy m/z (< 3 ppm) and isotopic pattern matching. A pooled quality control sample was analyzed intermittently throughout the sequence to monitor instrument stability.

### Untargeted metabolomics analysis

Liver samples were weighed and transferred to bead-beating tubes (kidney: 1.5 mm zirconium beads; liver: 2.8 mm steel beads), to which 100 μL of ice-cold water was added prior to homogenization at 4,350 RPM for 30s. Biphasic liquid–liquid extraction was initiated by the sequential addition of 400 μL ice-cold methanol and 200 μL ice-cold chloroform (effective ratio 2:1 chloroform:methanol), followed by vortexing and incubation at −20°C for 2 h. The tubes were centrifuged for 5 min, and 90% of the upper aqueous–methanol layer was transferred to a fresh tube and evaporated using SpeedVac. Dried extracts were reconstituted in 20% methanol (v/v) and normalized to tissue mass prior to LC-MS/MS injection. Untargeted metabolite profiling was performed using a Bruker Elute UHPLC system coupled to a Bruker Daltonics Impact II quadrupole time-of-flight (QqTOF) mass spectrometer operating in the positive electrospray ionization (ESI) mode. Chromatographic separation was performed on a Hypersil GOLD aQ C18 reversed-phase column (150 × 2.1 mm, 1.9 μm; Thermo Fisher Scientific) maintained at 35°C, with the autosampler held at 4°C and an injection volume of 5 μL. The binary mobile phase comprised 10 mM ammonium formate with 0.1% formic acid in water and methanol with 0.1% formic acid, delivered at a constant flow rate of 0.3 mL/min. Mass spectrometric acquisition was performed across m/z 50–1,000 with a capillary voltage of 4.5 kV, gas temperature of 200°C, drying gas (N₂) flow rate of 8.0 L/min, and nebulizer pressure of 2.5 bar. Data processing, feature detection, and annotation were performed using Metaboscape 2022 (Bruker Daltonics) with the following parameters: minimum spectral threshold of three spectra per feature across all samples with recursive filling across four spectra, ≥75% feature presence per sample group, retention time window of 1.0–20.0 min, mass range of 50–1,000 Da, retention time alignment tolerance of ±30 ms, and ion deconvolution for [M+H]⁺, [M+NH₄]⁺, [M+Na]⁺, [M+K]⁺, and [M+H−H₂O]⁺ adducts. Spectral annotation was performed hierarchically against HMDB and MONA positive mode reference libraries using m/z tolerances of 5.0. Drugs and exposomes identified using DrugBank were removed from the final analysis.

### Targeted lipidomic analysis

Internal standards mixture was made for omega 3 and omega 6 fatty acids, their hydroxy derivatives, specialized pro lipid mediators (SPMs), and internal (deuterium) standards (Cayman Chemical, MI, USA), and LC-MS/MS grade water, formic acid, and methanol were used (Sigma-Aldrich, MO, USA). Approximately 20 mg of liver tissue samples (subset of samples) were homogenized in 1 mL of methanol containing 100 pg of an internal standard mixture using Precellys 24 (Bertin Technologies, Montigny-le-Bretonneux, France) for approximately 30 s at 5000 rpm. Proteins were precipitated by keeping the samples on ice for 45 min, then vortexed and centrifuged at 15000 rpm for 10 min at 4°C. Lipids were dried by evaporating methanol at 37°C under a stream of nitrogen gas, and the samples were reconstituted in a 50:50 mix of water and methanol. The samples were centrifuged again, and the supernatant was transferred to HPLC vials. Liquid chromatography-tandem mass spectrometry data processing was performed using Sciex OS library, as previously described. ^10^ The final lipid concentration was represented as pg/ 50 mg of tissue.

### Cytokine array

Liver tissue sections were harvested, homogenized, and treated with a protease/phosphatase inhibitor cocktail (Cell Signaling Technology, MA, USA). Cytokine levels were evaluated using the Proteome Profiler Mouse XL Cytokine Array (ARY028; R&D Systems, Boston, MA, USA) for 111 analytes involved in the inflammatory response, according to the manufacturer’s instructions. The array panels were visualized and captured using a ChemiDoc Imager (Bio-Rad, Inc., CA, USA). The pixel densities of the cytokine blot spots were analyzed using Fiji ImageJ software (NIH, MD, USA) and normalized using reference spots as per the kit instruction.

### Integrated multi-omics analysis

Multi-omics data integration was performed using multi-omics factor analysis (MOFA), ^11^ implemented in the MOFA2 R package (version 1.8.0) with the mofapy2 Python backend via basilisk. Four omics datasets, namely, RNA-seq, proteomics, untargeted lipidomics, and untargeted metabolomics, were analyzed. Each dataset was pre-processed prior to integration, including filtering and log2 normalization. For each omics layer, features with significant differential expression between groups (Limma, p < 0.05) and high variance were selected, as suggested for MOFA implementation. The MOFA model was configured with two latent factors, Gaussian likelihoods for all omics types, and trained with 3000 iterations using the default sparsity-prior setting. The model output factor values (sample scores) and feature weights (loadings) were correlated with the sample metadata to identify the factors associated with group separation. Factor interpretation was performed using the model output, and the interpretation was performed as follows: The variance explained was visualized using bar plots and heatmaps to identify factors capturing shared versus data-type-specific variations. Biological annotation of each factor was performed using overrepresentation analysis of top-weighted features. This comprehensive approach enabled the identification of latent factors representing coordinated molecular responses across multiple omics platforms. Integrated multi-omics analysis by MOFA was also compared with Weighted Gene Co-expression Network Analysis (WGCNA) method adapted for multi-omics.^12^ Briefly, WGCNA was performed on the same set of selected features using the WGCNA R package. This approach clusters genes into modules based on the similarity of their expression profiles across all samples, rather than analyzing genes individually. Each module was summarized by a representative expression profile (the module eigengene), which was then correlated with transplantation status (OLT vs. Sham) to identify modules significantly associated with the condition.

### Signaling pathways, transcription factors activity and network analysis

To infer signaling pathways and transcription factor activity from differential expression data, we applied Pathway RespOnsive GENes (PROGENy) ^13^ and Collection of Transcriptional Regulatory Interactions (CollecTRI) ^14^ using the decoupleR. Human-derived PROGENy pathway signatures (top 500 responsive genes per pathway) and CollecTRI regulons were retrieved using the Python decoupler package (v2.1.4; Python v3.10) and mapped to mouse orthologs using the babelgene R package. The resulting mouse networks comprised 14 pathways (6,145 pathway-gene associations) for PROGENy and 1,143 transcription factors (40,467 regulatory interactions) for CollecTRI analysis. Network files were cached locally as static reference files to ensure reproducibility of the analyses.

For each dataset, log2 fold change values from differential expression analysis (DESeq2 for RNA-seq; limma for proteomics) were used as input. Pathway activity was estimated using a weighted mean model (1,000 permutations), and transcription factor activity was estimated using a univariate linear model, both implemented in decoupleR, requiring a minimum of five target genes per pathway/regulon. To account for multiple hypothesis testing, the resulting p-values were adjusted using the Benjamini-Hochberg method and considered significantly altered at adjusted p < 0.05.

Mouse-specific transcription factors were further explored in the Animal Transcription Factor Database (v4.0) to account for species-specific regulations. ^15^ Network analysis of features was performed using CytoScape (v3.10.4) with the STRING and CytoHubba applications.

### Cross-omics correlation, network construction and topological analysis

Multi-omics data encompassing RNA sequencing (RNA-seq), proteomics, lipidomics, and metabolomics were integrated to investigate the molecular interactions across biological layers. Following quality control and normalization of each omics dataset, pairwise Pearson correlation analyses were performed between all features across each omics combination. Correlation coefficients with absolute values exceeding 0.7 and false discovery rate (FDR)-adjusted p-values below 0.01 were considered biologically significant and were retained for network construction. To ensure robustness, only features with complete data across at least 70% of the samples within each omics layer were included in the analysis.

A correlation network was constructed using all significant cross-omics correlations, where the nodes represented features (RNAs, proteins, lipids, and metabolites), and edges represented significant correlations between features from different omics layers. Network topology was characterized using degree, betweenness, and eigenvector centralities to identify hub nodes. Community structure was detected using the Louvain algorithm to identify functionally coherent modules. Hub proteins and RNAs were identified based on their connectivity to lipids and metabolites, whereas hub lipids and metabolites were identified based on their connectivity to proteins and RNAs. All correlation and network analyses were performed using R packages.

### Statistics

Data from all omics and cytokine arrays were processed using the R package (version 4.3.3). For RNAseq count data, the standard analysis was executed in R utilizing the DESeq2 package. The Limma package in R was employed for the standard analysis of proteomics LFQ data. Metabolite and lipid levels were compared using abundance data transformed by log2. Statistical significance was determined through a two-sided Welch’s t-test (accounting for unequal variance), with p-values adjusted for multiple comparisons via the Benjamini-Hochberg method. Changes were deemed significant if the adjusted p-value was < 0.05. Histological quantification and plasma markers were evaluated using GraphPad Prism (version 6.0h). Data normalization, when necessary, was achieved through log2 transformation, and group comparisons were made using Student’s t-test, maintaining a Type I error rate of 5%. Unless specified otherwise, values are presented as mean ± SD.

## RESULTS

### Live graft injury and function assessment

To induce mild-to-moderate injury, the cold storage period was extended from the standard 30 min to 2 h. Liver function, apoptosis, and histological injury were evaluated 24 h post-transplantation. Compared with sham-operated mice, OLT recipients exhibited 9–20 times elevations in serum AST, ALT, and ALP levels, indicating significant hepatocellular and hepatobiliary injury (Fig. 1A–C). Blood glucose levels were also significantly increased following OLT, suggesting potential dysregulation of hepatic glucose metabolism. (Fig. 1D).

**Figure 1.**
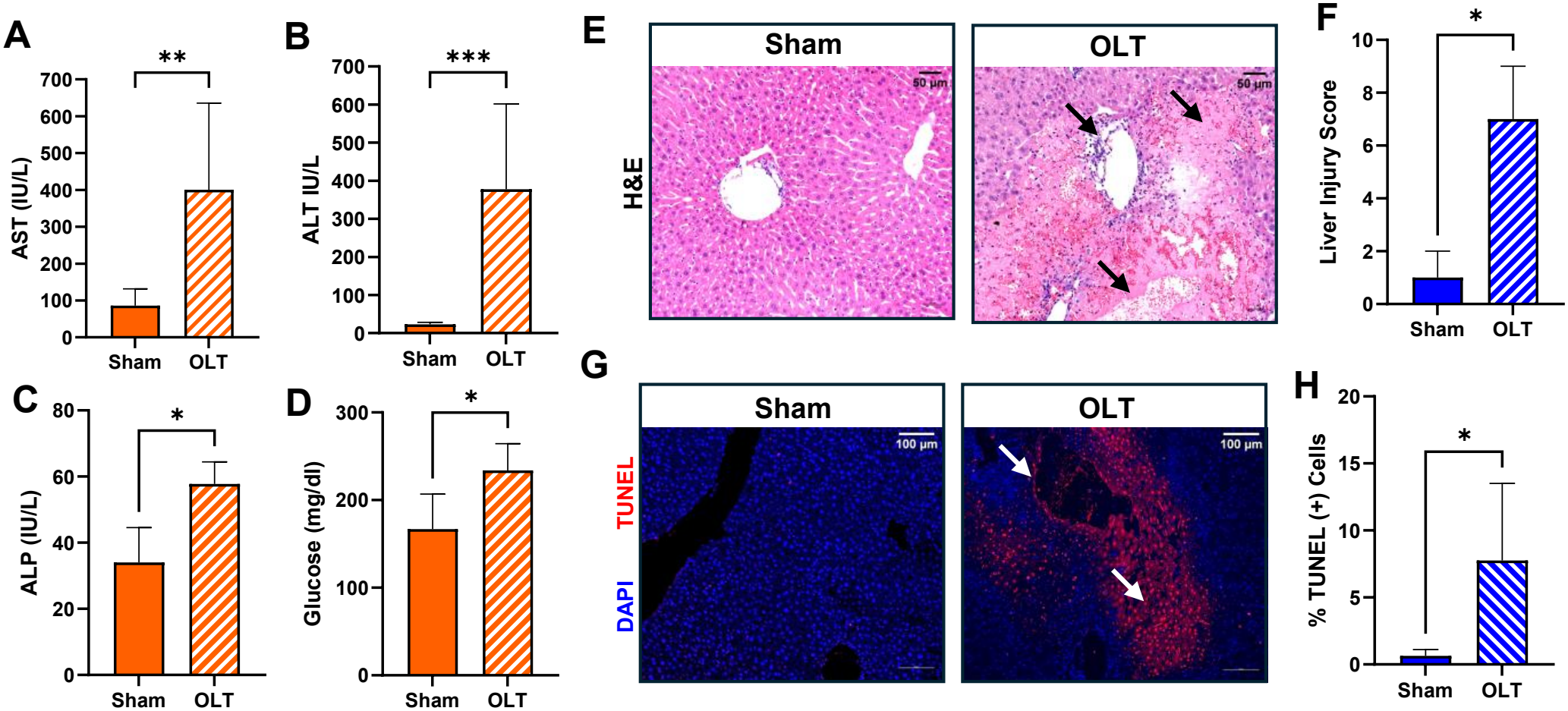
Blood plasma aspartate aminotransferase (AST) (A), alanine aminotransferase (ALT) (B), alkaline phosphatase (ALP) (C), and glucose (D) levels were significantly higher in mice 24 h after orthotopic liver transplantation (OLT) than those in the sham group. H&E staining showing hepatocellular necrosis, loose connective tissue, subendothelial hemorrhage, and vascular damage (black arrows) (E) and its quantification showing larger injured area and higher Suzuki score in OLT liver as compared to sham (F). Representative TUNEL-stained images showing necroptotic areas (white arrows) (G) and quantification showed significantly larger injured areas in transplanted liver grafts than in sham liver (H). Histological quantification was performed using QuPath. The data were analyzed statistically using an unpaired t-test and Wilcoxon rank sum analysis (GraphPad Prism V.10) with *p<0.05, **p<0.01, and ***p<0.001 (n=5 per group).

Histopathological examination of H&E-stained liver sections at 24 h post-transplantation revealed marked hepatic injury characterized by hepatocellular necrosis, disruption of normal hepatic architecture, inflammatory cell infiltration, sinusoidal congestion, and focal hemorrhage. Semiquantitative histological assessment demonstrated a significantly higher Suzuki injury score in OLT grafts than in livers from sham-operated mice (Fig. 1E and F). TUNEL staining demonstrated a substantial increase in apoptotic hepatocytes in the OLT grafts, which was confirmed by quantitative analysis showing a significantly higher percentage of TUNEL-positive cells compared to the sham controls. (Fig. 1G and H). Moreover, liver grafts with higher plasma ALT levels exhibited greater numbers of TUNEL-positive cells, suggesting an association between biochemical and histological indicators of hepatic injury.

### Multi-omics analysis of transplanted liver

To comprehensively characterize the molecular alterations induced by OLT, we performed four complementary untargeted multi-omics, including RNA sequencing (RNA-seq), proteomics, lipidomics, and metabolomic analyses. After filtering, the datasets included 20,370 transcripts, 6,218 proteins, 1,475 lipids, and 160 metabolites. A comparison between the transplanted liver graft and sham liver revealed 1,385 significant differentially expressed genes (DEGs), 574 differentially expressed proteins, 817 differentially abundant lipids, and 37 significantly altered metabolites (Fig. 2A-D).

**Figure 2.**
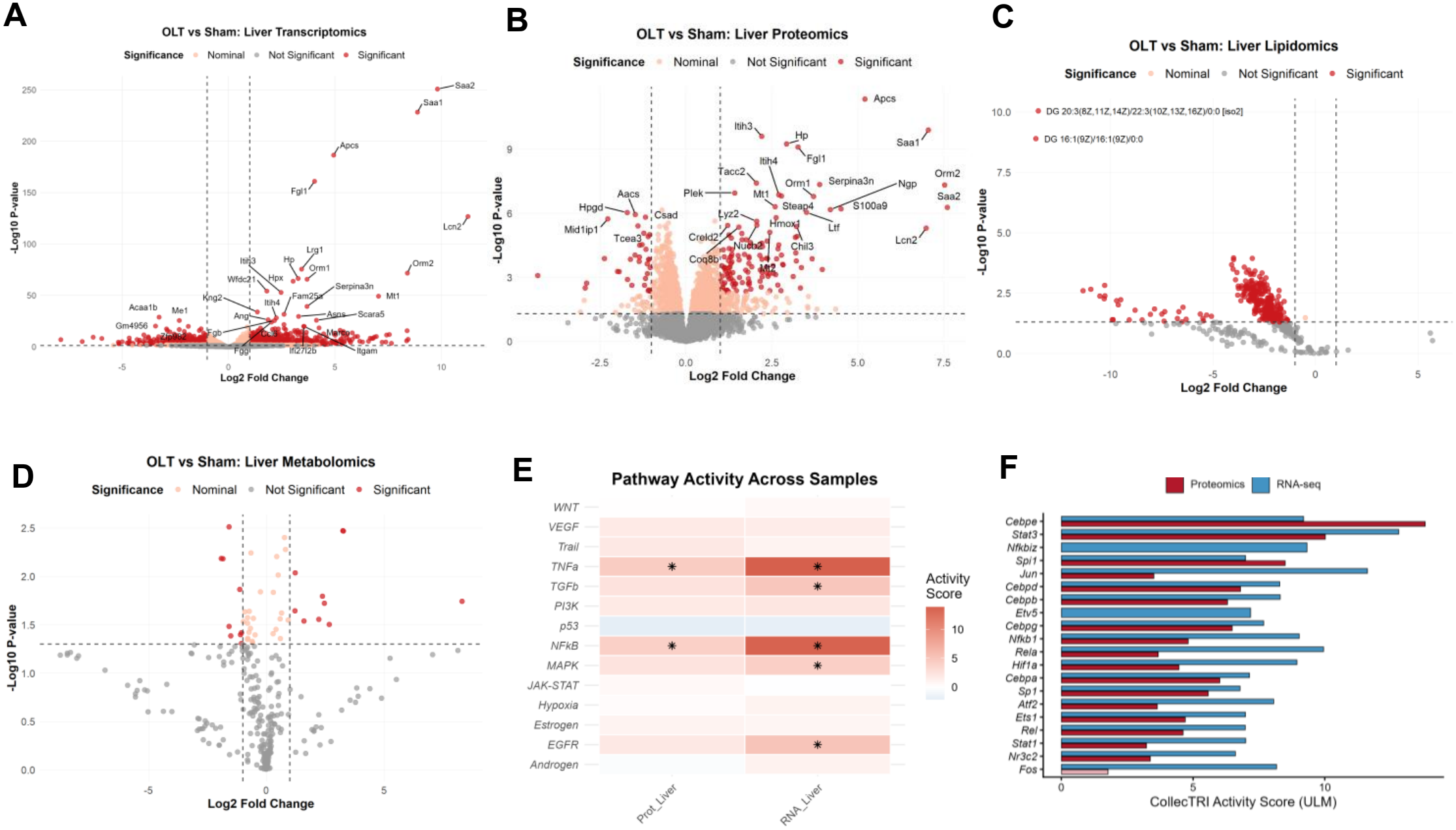
Volcano plots of RNA-seq (A), proteomics (B), untargeted lipidomics (C), and untargeted metabolomics (D) showing upregulated and downregulated features in OLT livers compared to sham-operated livers. Top signaling pathways enriched by RNA-seq and proteomics features analyzed using PROGENy (* adjusted p <0.05) (E). Top regulons in the RNA-seq and proteomics significant features identified using CollecTRI with their activity scores (F). The data were statistically analyzed using R (n=5 per group in each omics layer).

### Transplanted liver signaling pathway and transcription factor activity

To characterize the molecular pathways underlying the liver response to OLT, we performed pathway activity inference on RNA-seq and proteomic differential expression data. Out of 19,096 transcripts tested, 4380 overlapped with the PROGENy pathway signatures and 5138 overlapped with CollecTRI regulons. PROGENy analysis identified five pathways as significantly altered (adjusted p < 0.05), with tumor necrosis factor-alpha (TNFa; score = 13.6) and nuclear factor-kB (NFkB; score = 13.5) showing the strongest activation, followed by transforming growth factor-beta (TGFb; score = 5.94), epidermal growth factor receptor (EGFR; score = 4.96), and mitogen-activated protein kinase (MAPK; score = 4.16) signaling (Fig. 2E).

Consistent with these pathway-level findings, CollecTRI-derived transcription factor activity inference identified 140 regulons as significantly altered (adjusted p < 0.05). The most strongly activated regulons included Stat3 (score = 12.8), Jun (score = 11.6), and Rela (score = 9.95); the latter a core subunit of the NFkB transcription factor complex along with Nfkbiz, Cebpe, Nfkb1, Hif1a, Cebpb, Cebpd, and Fos (Fig. 2F).

Similarly, of the 6,241 proteins tested, 1919 overlapped with the PROGENy pathway signatures and 2420 overlapped with CollecTRI regulons. The top two pathways and 94 regulons (adjusted p < 0.05) were in concordance with the PROGENy and CollecTRI results from the RNAseq transcripts (Fig. 2E&F). The convergence of independently derived pathway and regulon level analyses on NFkB-associated signaling (PROGENy: NFkB pathway; CollecTRI: Rela, Nfkb1, Nfkbiz) provides orthogonal support for the activation of this pathway in OLT liver, consistent with its established role in hepatic ischemia-reperfusion and transplant-associated inflammatory injury.

### MOFA analysis of transplanted liver

To integrate molecular alterations across multiple omics layers, we performed unsupervised MOFA and WGCNA methods on the top 400 RNA, 300 proteins, 350 lipids, and 100 metabolites significant features (collectively referred to as features). Both methods yielded one dominant module that distinguished the OLT from the sham group; however, the MOFA model showed better segregation of the groups than WGCNA (Fig. 3A).

**Figure 3.**
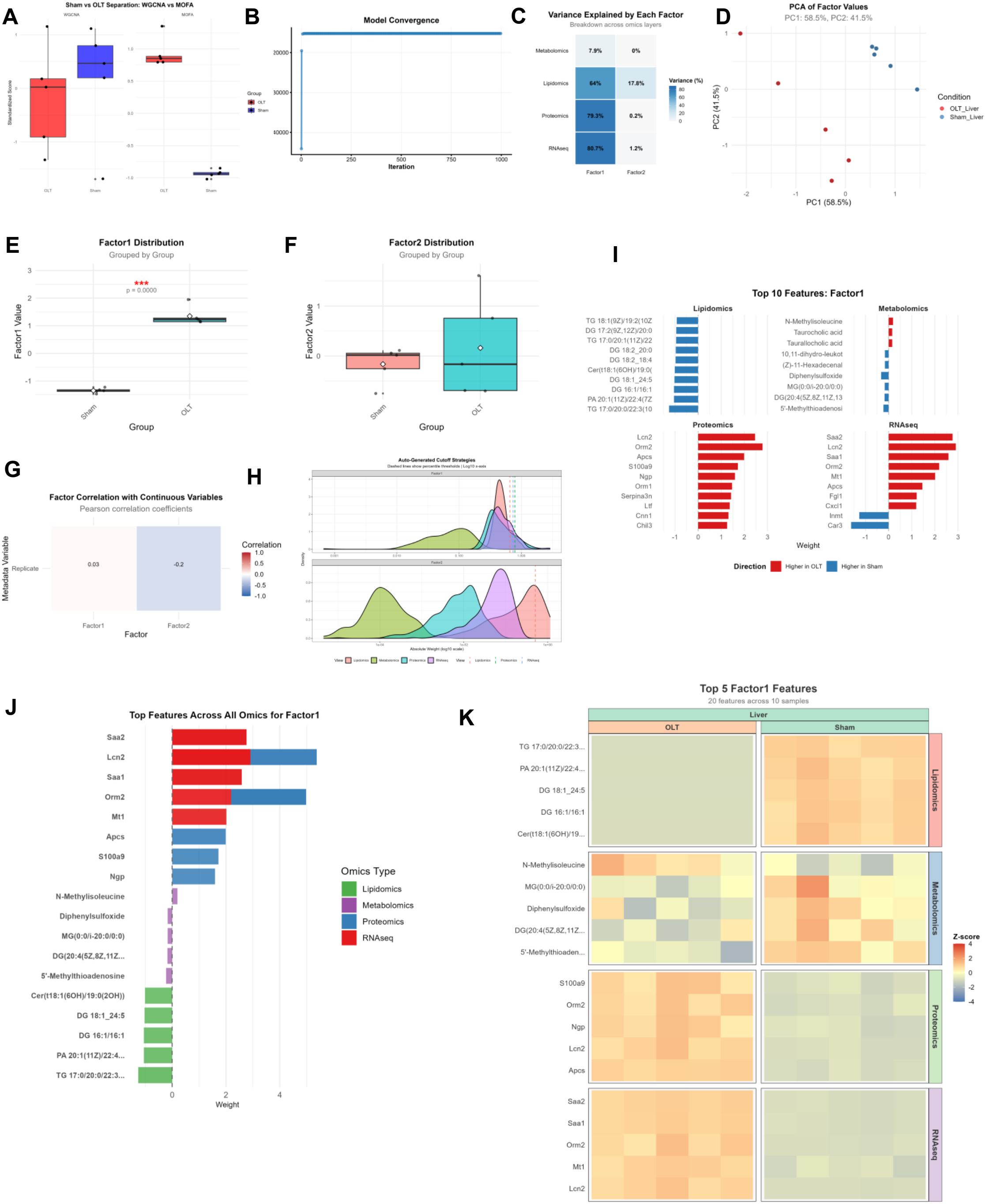
Unsupervised multi-omics factor analysis (MOFA) integration of DEGs from RNA-seq, proteomics, untargeted lipidomics, and untargeted metabolomics to identify OLT-driven features. MOFA Factor 1 comparison showing better group segregation than that of the WGCNA outcome (A). MOFA model stable interaction outcomes (B) in the training set. Data variance heatmap for each omics layer (C). Top Factor 1 feature selected using thresholding for each omics layer (D). Correlation of factors with variables (E). Metadata integration outcome PCA plot (F). Group-wise distribution of data showing Factor 1 significantly segregating between groups (G). Top 10 Factor 1 features per omics layer (H). Top-weighting features of Factor 1 (I). Heatmap of the top five Factor 1 features per omics layer (J). The data were statistically analyzed using the MOFA2 package in R (n=5 per group in each omics layer).

The selected MOFA model converged successfully (Fig. 3B) and identified two latent factors: Factor 1 explained the majority of the variation in proteomics (79.3%), RNA-seq (80.7%), and lipidomics (64%), whereas metabolomics contributed a smaller portion of the explained variance (7.9%), suggesting that metabolic changes have a high variance within groups (Fig. 3C). Principal component 1 (PC1) and principal component 2 (PC2) explained 58.5% and 41.5% of the total variance, respectively (Fig. 3D). Correlation analysis incorporating sample metadata demonstrated that Factor 1 predominantly drove group differences, whereas Factor 2 lacked significant associations with the groups and was therefore excluded from subsequent analyses (Fig. 3E-G).

To enhance the specificity of the analysis, feature selection thresholds were applied within each omics dataset to isolate the most weighted variables associated with Factor 1 (Fig. 3H), and the selected 60 RNAseq, 45 proteomics, 53 lipidomics, and 20 metabolomics features were further analyzed (Supplementary Table 1). The top 10 features predominantly originated from RNA-seq and proteomics, with metabolomics and lipidomics features also contributing, reflecting the integrative power of MOFA across multiple omics layers (Fig. 3I&J). Heatmap visualization of the top five features from each omics layer demonstrated a clear and distinct separation between groups, confirming that these integrated molecular signatures robustly distinguish transplanted liver grafts from sham controls (Fig. 3K).

### Integrated multi-omics analysis identifies molecular pathways associated with liver injury and tissue repair following transplantation

The MOFA Factor 1 features were further analyzed for enrichment analysis. The RNA-seq and proteomic feature-enriched pathways were closely aligned with the known biological processes involved in liver injury and recovery after transplantation. The upregulated Gene Ontology (GO) and KEGG pathways, such as acute-phase response, leukocyte migration, wound healing, phagocytosis, coagulation, and neutrophil migration, reflect the active immune and inflammatory response characteristics of post-transplant liver injury. These processes are essential for initiating tissue repair and the defense mechanisms. These acute-phase proteins and neutrophil recruitment are critical for clearing damaged cells and pathogens, whereas coagulation and hemostasis pathways contribute to tissue remodeling and prevention of excessive bleeding during repair processes. Conversely, the downregulated pathways related to steroid, bile acid, hormone, and fatty acid metabolism indicate the suppression of normal liver metabolic functions, which is a common feature of hepatic injury and transplantation. The liver’s role in lipid and steroid metabolism is temporarily compromised during injury, reflecting metabolic reprogramming as the organ prioritizes immune activation and tissue repair over routine metabolic processes (Fig 4A and B).

**Figure 4.**
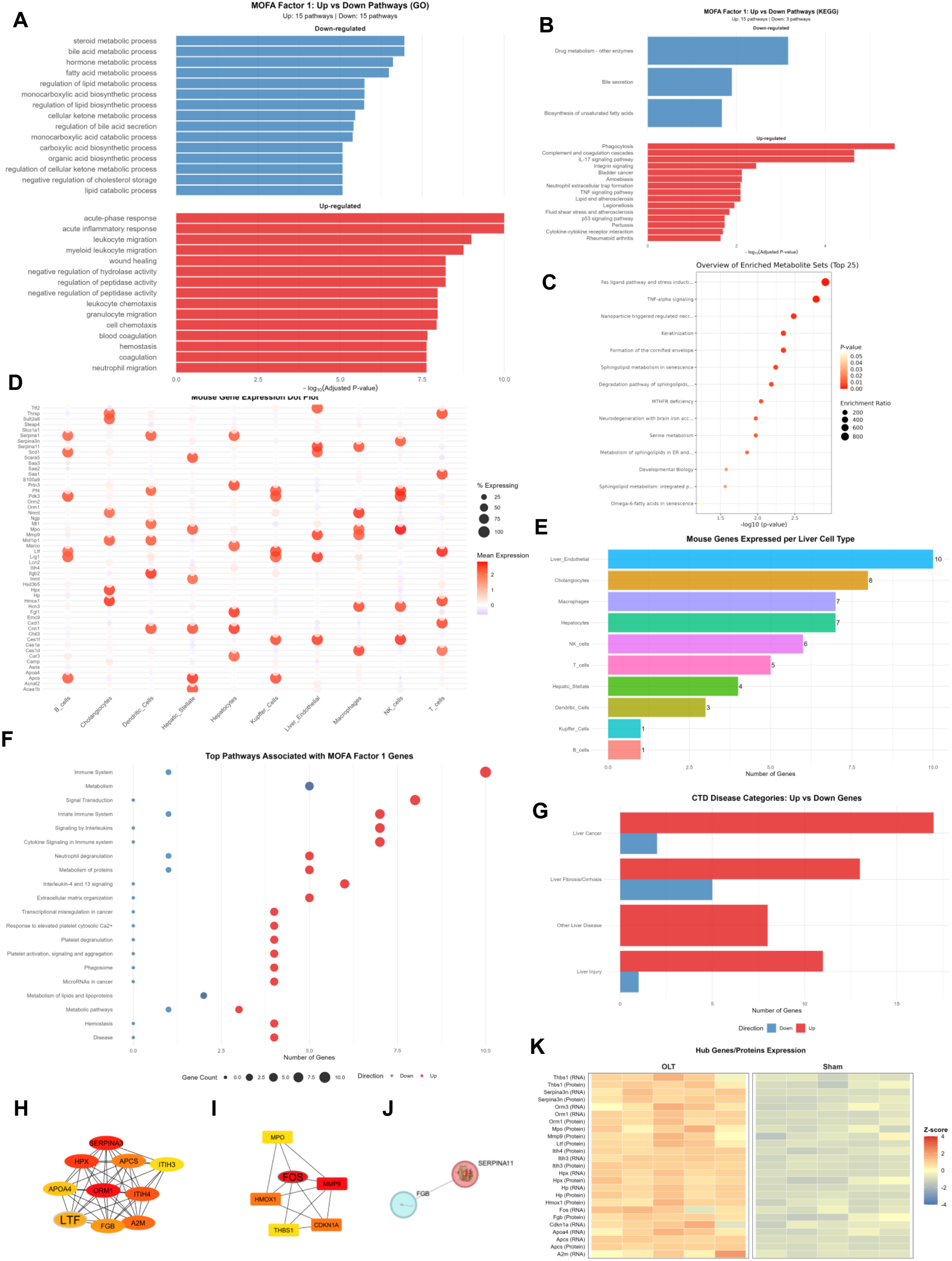
MOFA Factor 1 top feature enrichment and network analysis results. GO (A) and KEGG (B) enrichment pathways of upregulated and downregulated RNAs/proteins. MetaboAnalyst lipid and metabolite enrichment analyses (C). CellChat localization of RNA/proteins (D) and their distribution in mouse liver cell types (E). Factor 1 human orthologous enrichment in liver diseases and related mechanisms in the CTD database (F and G). Hub gene MCC network analysis of CTD-enriched genes related to acute liver failure (H) and reperfusion injury (I). CTD liver regeneration enrichment network (J). Heatmap of all CTD-associated hub genes (K).

Lipid and metabolite pathway enrichment analysis identified relatively few features within each pathway, limiting pathway-level interpretation compared to transcriptomic and proteomic analyses (Fig. 4C).

### Cellular localization of features in the liver

Cellular localization analysis of the top features associated with MOFA Factor 1 in mouse liver tissue using the CellChat package in R indicated that multiple liver cell types were involved in the response to injury and recovery after OLT. RNA and protein markers were predominantly localized to hepatocytes, liver endothelial cells, macrophages, and cholangiocytes. These cell types are likely the primary responders to IRI, reflecting their central roles in hepatic function, vascular integrity, immune response, and bile duct maintenance after transplantation (Fig. 4D and E).

### MOFA features enrichment to liver database

The top features of MOFA Factor 1 from RNA-seq and proteomics were converted to unique human orthologs (Supplementary Table. 2) and matched against the Comparative Toxicogenomic Database (CTD) for liver regeneration and liver disease-related genes and pathways. The top pathways associated with these liver diseases were immune system mechanisms enriched by upregulated CDKN1A, FOS, HMOX1, LCN2, MMP9, IL1RN, MPO, SOCS3, LTF, and CD14, and metabolism enriched by downregulated CA3, INMT, MID1IP1, PKLR, SULT2A1, and NUDT7 (Fig. 4F). A total of 16 genes were associated with liver cirrhosis/fibrosis, 12 with hepatocellular carcinoma, and fewer than 10 genes were associated with other liver injury-related conditions documented in the CTD (Fig. 4G). Network analysis identified hub genes in these human orthologs associated with acute liver failure/fibrosis (Fig. 4H) and liver reperfusion injury (Fig. 4I). However, only SERPINA11 and FBG were found in the liver regeneration category (Fig. 4J).

The MOFA Factor 1 selected features were not sufficient to characterize the signaling pathways using PROGENy. CollecTRI identified 38 regulons that were retained by MOFA Factor 1 out of 140 regulons from the RNA-seq significant features. The most strongly activated regulons included Stat3, Cebpd, Rela, and Nfkb1 (Supplementary Table 3). Twenty-three out of 94 regulons were also retained by MOFA from the proteomics significant features list. However, only two transcription factors were identified in the Animal Transcription Factor Database for mice, that is, Ltf and Fos. Its human ortholog, LTF, was in the acute liver failure network, and FOS was in the liver reperfusion injury network (Fig. 4H&I). The expression patterns of all hub genes are represented as a heatmap in Fig 4K

### Multi-omics correlational network reveals extensive molecular coordination in transplanted liver

Cross-omics correlation analysis of MOFA Factor 1 features identified 9,592 significant correlations (|r| > 0.6) across the RNA, protein, lipid, and metabolite layers. Among these, 7359 high-confidence correlations (|r| > 0.7) were retained, including 2859 positive and 4500 negative correlations (-0.996 < r >0.996). Community detection analysis partitioned the integrated network into six highly interconnected modules (Fig. 5A). The integrated network comprised 160 nodes (60 RNAs, 29 proteins, 53 lipids, and 18 metabolites), with RNA-lipid and protein-lipid interactions representing the predominant cross-omics connections (Fig. 5B). The top networks between proteins/RNAs and lipids/metabolites showed extensive positive and negative correlations between transcript/protein hubs and multiple lipid classes, including triglycerides (TGs), diglycerides (DGs), phospholipids (PE, PC, and PA), ceramide (Cer), and fewer metabolites (Fig. 5C). Hub analysis of correlations (|r| > 0.8) revealed top proteins bridging lipids and metabolites, including Prg4 (degree = 50), Ltf (degree = 50), and Cnn1 (degree = 47), whereas top RNAs included Orm2 (degree = 66), Apcs (degree = 57) and Hpx (degree = 50) (Fig. 4D-F). TG 17:0/17:2 (degree = 83), DG 17:0/22:3 (degree = 84), and DG 18:2_18:4 (degree = 82) were the top known lipid hubs, whereas some important known metabolites observed were 3-ketohexose (degree = 44), PGF1alpha (degree = 33), creatine (degree = 33) taurallocholic acid (degree = 46) and taurocholic acid (degree = 46) (Fig. 5G-I). These findings establish a comprehensive multi-omics correlation landscape and identify highly connected proteins, lipids, and metabolites as key molecular hubs in the integrated network.

**Figure 5.**
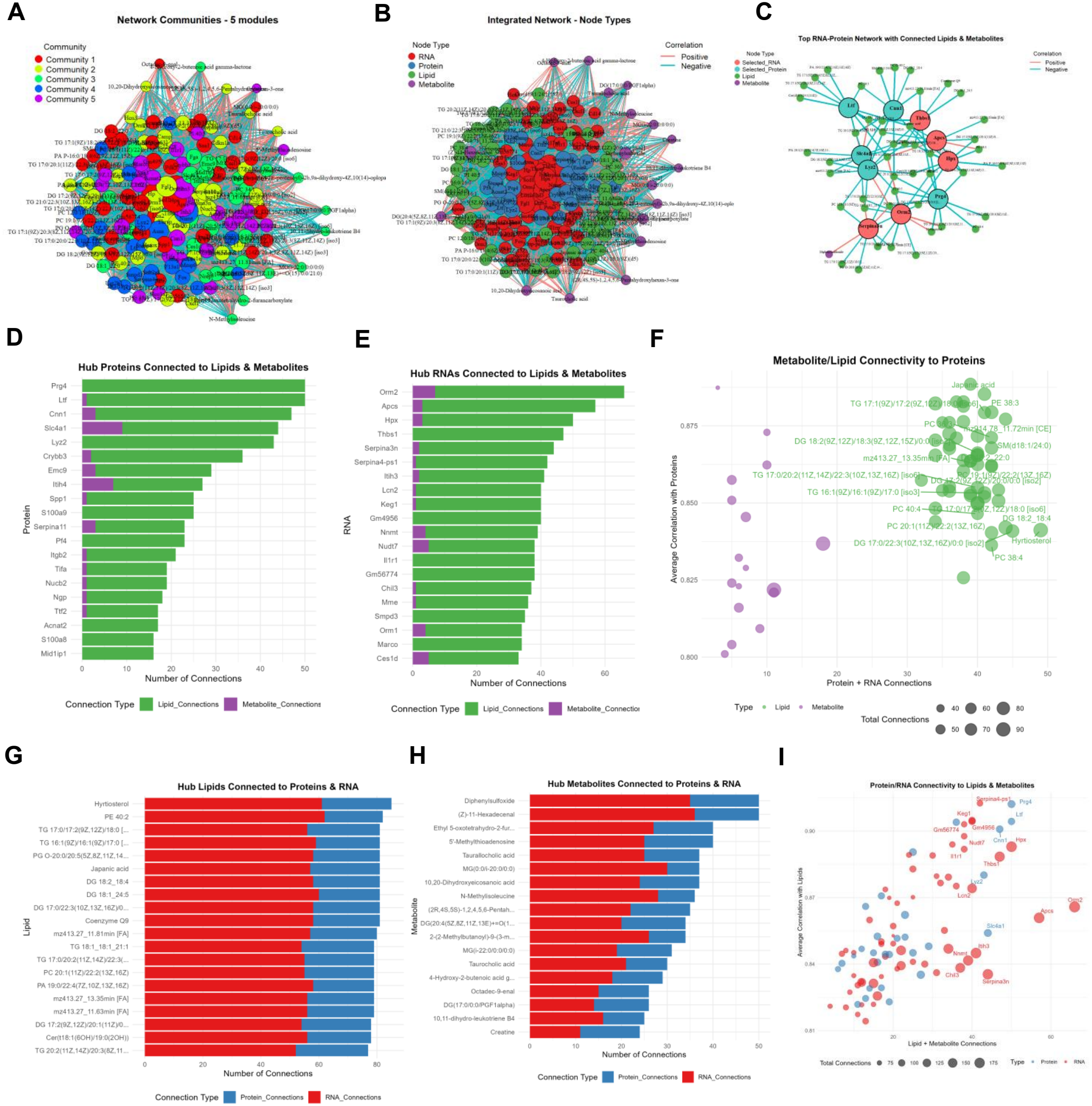
Correlation (| r|> 0.7) of Factor 1 features and integrated networks and topography. Integrated networks belonging to the six clusters (A). Integrated networks labelled with omics types (B). Top five RNA and protein networks with the top ten lipids and metabolites (C). Hub RNA and proteins with the highest number of lipid and metabolite networks (D). Scatter plot showing the connectivity of hub RNA and proteins (E). Hub lipids and metabolites with the highest number of networks with RNA and proteins (D). Scatter plot showing the connectivity of hub lipids and metabolites (E). All analyses were performed using R packages.

Although these correlation networks identify potential functional relationships, they do not establish causality or directionality. Experimental validation through perturbation studies is required to confirm the regulatory roles of these hubs.

### Targeted lipidomic inflammatory and pro-resolving lipid mediators upregulated in transplanted liver

Quantitative targeted lipidomic analysis of 52 lipid metabolites of arachidonic acid (AA), docosahexaenoic acid (DHA), eicosatetraenoic acid (EPA), and adrenic acid was conducted. Targeted lipidomic profiling demonstrated good data quality after normalization. Principal component analysis (PCA) showed a clear separation between the OLT and sham samples, indicating distinct lipid mediator profiles following transplantation. The heatmap illustrates all lipid mediators in the OLT and sham groups (Supplementary Fig. 2A-C). Quantitative targeted lipidomics identified 11 significantly altered lipid mediators in transplanted liver grafts compared with those in sham controls. (Fig. 6A and B). OLT significantly increased AA metabolism via COX metabolites, including 12S-hydroxyheptadecatrienoic acid (12S-HHTrE) (logFC = 1.570, p=5.55E^-05^), prostaglandins PGF2a (logFC = 2.578, p= 0.016), PGD2 (logFC = 1.331, p=0.020), and thromboxane TXB2 (logFC = 1.199, p=0.023), compared to the sham group. The AA lipoxygenase metabolite 15-hydroxyeicosatetraenoic acid (ALOX), which is further converted to lipoxins LXA4 (5S-HETE; logFC= 2.096, p= 0.033) and LXB4 (logFC = 2.376, p= 0.006), was upregulated in the OLT group than in the sham group. The lipoxygenase metabolite 15-hydroxyeicosatetraenoic acid (15-HETE; logFC=0.970, omega-3 fatty acid-derived pro-resolving mediators, such as maresin conjugates in tissue regeneration 1 (MCTR1; log2FC = 2.260, p= 0.002) and 11-hydroxyeicosapentaenoic acids (11R-HEPE; logFC = 1.123, p = 0.015), were also significantly elevated following OLT. Similarly, omega-3 fatty acid-derived pro-resolving mediators maresin conjugates in tissue regeneration 1 (MCTR1; log_2_FC=2.260, p=0.002) and 11-hydroxyeicosapentaenoic acids (11R-HEPE; logFC=1.123, p=0.015) were also significantly elevated following OLT. Individual graphs of anti-inflammatory and pro-resolving lipid mediators are presented in Fig. 6C, with levels normalized to those of the sham group. Associated metabolic pathways for lipid metabolites are shown in Fig. 6D.

**Figure 6.**
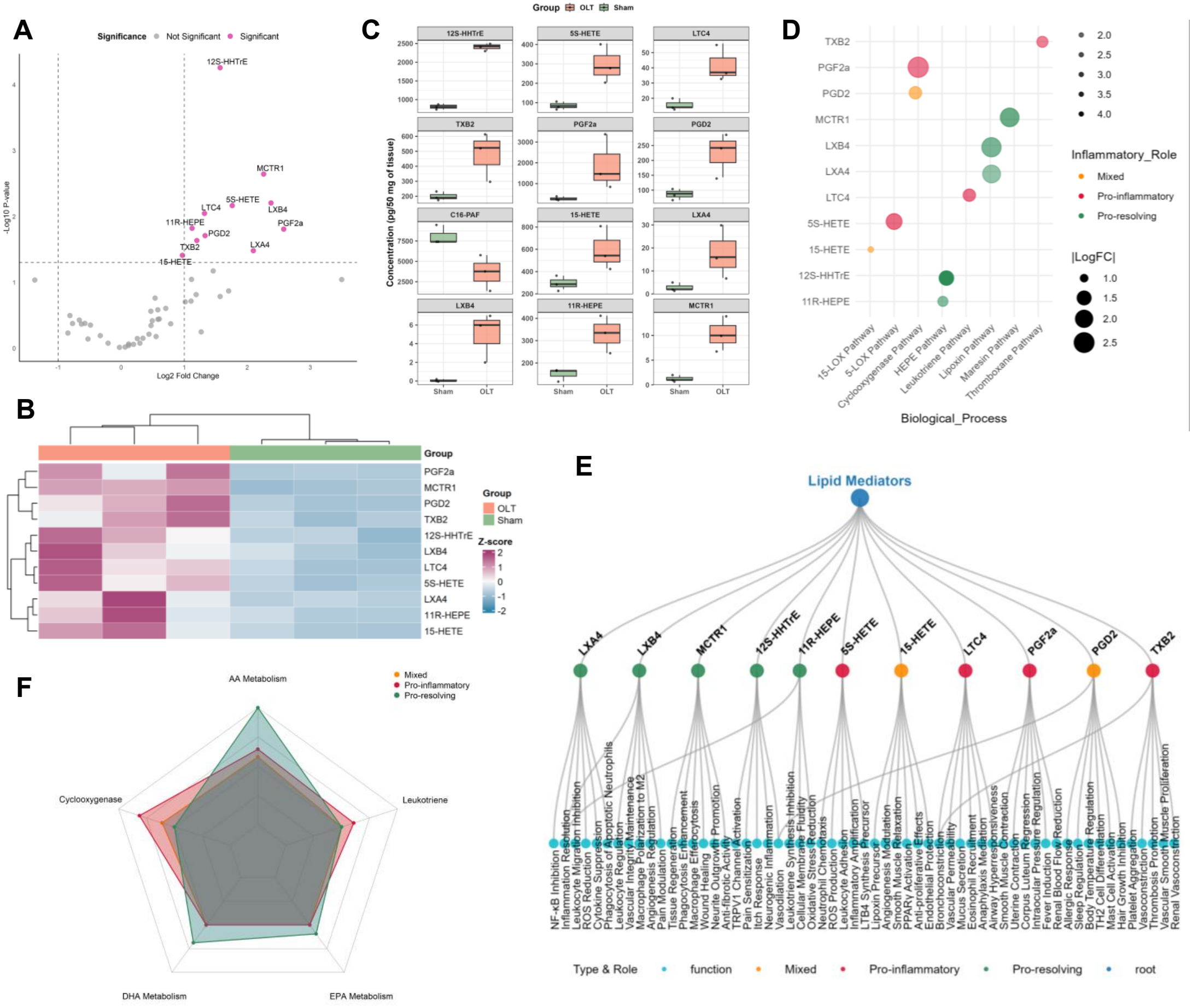
Quantitative LC-MS/MS targeted lipid analysis of orthotropic liver transplantation (OLT) compared to sham operation Volcano plot showing significantly upregulated lipid mediators in the OLT group (A). Quantitative bar graph of lipid mediators, including 12S-HHTrE, 5S-HETE, prostaglandin PGF2a, leukotriene LTC4, thromboxane TXB2, platelet-activating factor C16-PAF, 15 HETE, lipoxins LXA4 and LXB4, 11R-HEPE, and maresin MCTR1 (B). Heatmap of the top significant lipid mediators (C). Different cellular roles of lipid mediators that could be upregulated after OLT (D). Pro-inflammatory, pro-resolving, and mixed-response lipid mediator synthesis pathways activated after OLT (E). Radar plot showing a higher pro-resolving response than the inflammatory response after OLT (F). The quantity of lipid mediators was expressed as pg/50 mg of tissue and statistically analyzed using the Limma package in R (n=3 per group).

The pathways in which these lipid mediators are involved include AA metabolism, PPAR signaling, inflammatory mediator regulation of TRP channels, steroidogenesis, hypertrophic cardiomyopathy, bile secretion, neuroactive ligand-receptor interaction, and serotonergic synapse pathways (Fig. 6E). The total concentration of omega-3 fatty acid pro-resolving metabolites was higher than that of pro-inflammatory metabolites in the OLT liver grafts than in the sham livers, indicating that both inflammatory activation and endogenous resolution pathways are simultaneously engaged during the early response to LT (Fig. 6F).

### Cytokines array markers in transplanted liver graft

To independently validate the inflammatory molecular signature identified by MOFA and proteomic analyses, we performed cytokine array profiling, which revealed 25 upregulated cytokines in the OLT group compared to the sham group (Supplementary Table 4; Supplementary Fig. 3). Similar to MOFA Factor 1 proteomics, cytokine array markers upregulated in the transplanted liver graft were related to injury, inflammation, and angiogenesis, including Havcr1, also known as a tissue injury marker (Tim1), delta like-1 homolog (Dlk1), tumor necrosis factor (Tnf), chemokine Ccl3, Cxcl1, Cx3cl1, Ccl6, Cxcl10, and Ccl19. Furthermore, cytokines such as fms-related tyrosine kinase 3 ligand (Flt3l), interleukin 27 (Il27), interleukin 13 (Il13), and TNF receptor superfamily member 11b (Tnfrsf11b) were also higher in the grafted livers than in the sham group. Angiogenic factors included vascular endothelial growth factor A (Vegfa), endoglin (Eng), vascular cell adhesion molecule-1 (Vcam1), epidermal growth factor (Egf), and resistin (Retn). Immune cell markers also included Cd40 from the tumor necrosis factor (TNF) receptor superfamily, thrombopoietin (Thpo), Pentraxin 3 (Ptx3), Serpinf1, Serpine1 from the serpin peptidase inhibitor family, and complement factor D (Cfd) (Fig. 7A and B). Two of the top markers from MOFA analysis, i.e., Apcs and Lcn2, were also validated to be significantly higher in the OLT liver than in the sham group.

**Figure 7.**
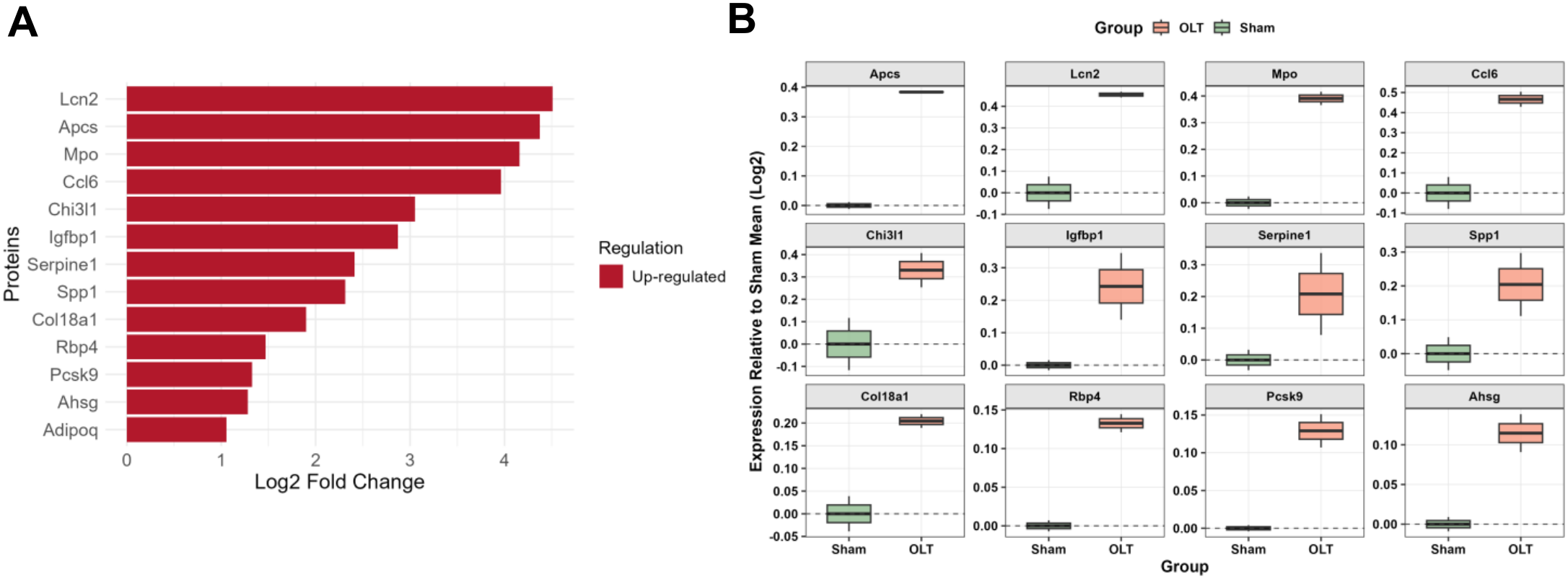
Cytokine array analysis of orthotopic liver transplantation (OLT) compared with sham. Upregulated cytokines arranged by log2 fold change (A). Higher levels of top cytokines represented as bar graph in OLT normalized to the sham (B). The data was analyzed using the Limma package in R (n=2 per group).

## DISCUSSION

This study used a multi-omics integration approach with an unsupervised model to identify high-weight features in liver grafts 24 h after transplantation. Our results show that MOFA is a powerful tool for identifying molecular drivers, even in studies with small sample sizes. The early environment inside the liver graft was found to be majorly divided into acute-phase IRI drivers and coordinators of injury resolution, as illustrated in Fig. 8. Within the critical first 24 h, a period decisive for graft survival, multi-omics profiling revealed significant changes across transcriptomic, proteomic, lipidomic, metabolomic, lipid mediator, and cytokine markers in liver grafts transplanted between healthy mice. Critically, this integrated analysis revealed the concurrent activation of pro-injury and pro-recovery pathways within the acute phase, challenging the traditional view that injury and recovery occur as sequential processes.

**Figure 8.**
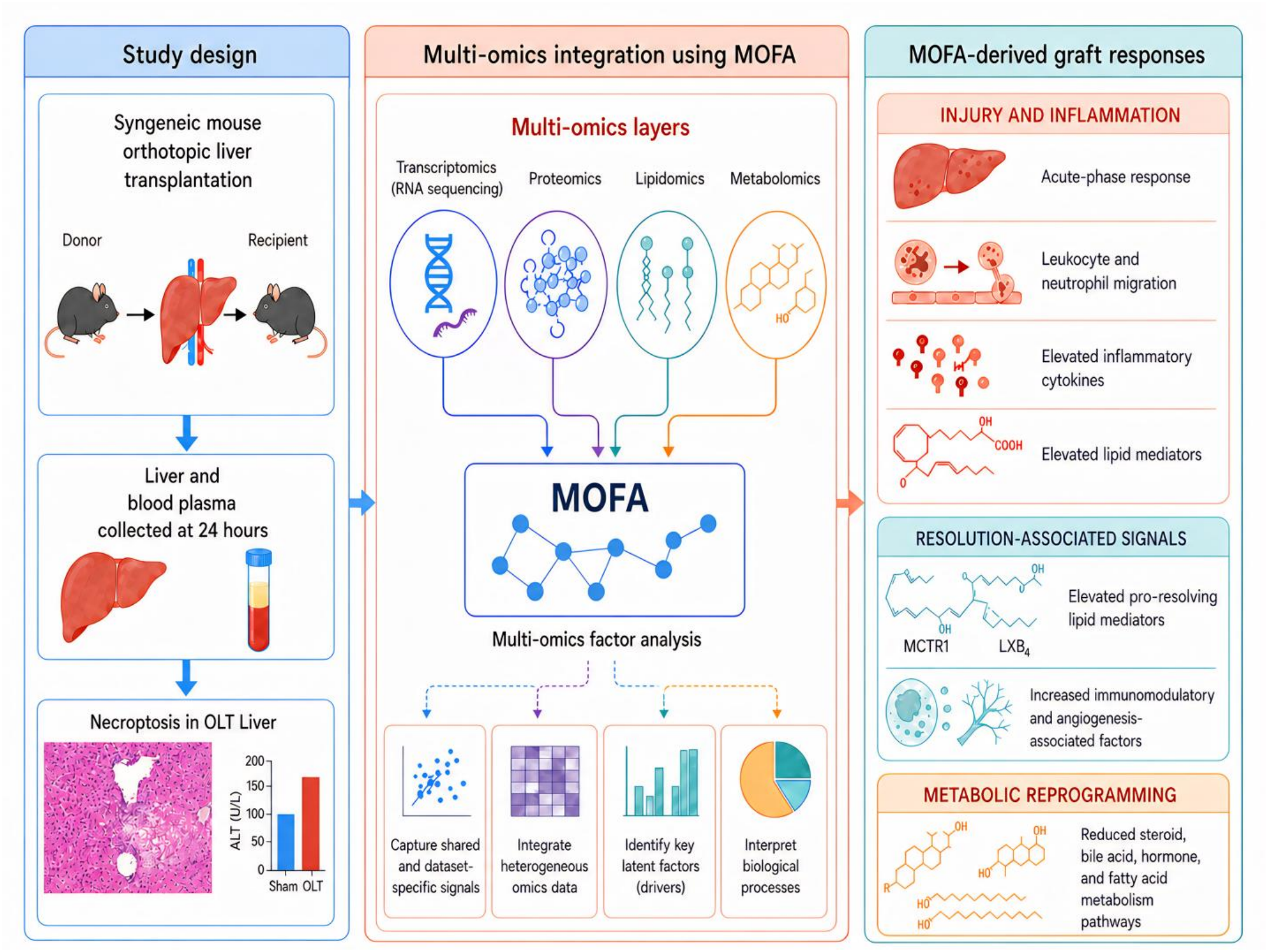
Summary of the study.

Histological assessment revealed moderate-to-severe injury in most liver grafts, with injury severity strongly correlated with plasma ALT levels, demonstrating consistency between histological and biochemical indicators of hepatic injury. The predominant injury patterns included hepatocyte death and vascular injury. Notably, a subset of liver grafts exhibited relatively mild tissue injury and limited hepatocyte death, as assessed by H&E and TUNEL staining, suggesting either less severe initial injury or more rapid recovery during the early post-transplantation period. Consistent with these histological findings, recipients of these grafts exhibited lower plasma ALT and AST levels than those with more severe graft injury.

Among the MOFA-selected upregulated RNA-seq and proteomics features, only a few were associated with recovery, and the majority were associated with injury. The recovery-associated upregulated markers included Cdkn1a, Fos, Hmox1, Il1rn, Mt1, Pf4, Socs3, Steap4, and Fgl1. These markers have been linked to hepatoprotection, feedback control, oxidative defense, and regeneration-associated priming in certain liver contexts. ^16–20^ Conversely, the genes associated with injury included Cxcl1, Cd14, Itgb2, Lcn2, Ltf, Lyz2, Marco, Mmp9, Mpo, Ngp, Prtn3, S100a8, S100a9, Saa1, Saa2, Saa3, Serpine1, Spp1, Thbs1, Hp, Hpx, Orm1/2/3, Apcs, Fga, Fgb, F13a1, Itih3, Itih4, Lrg1, Camp, Chil3, Cnn1, Il1r1, and Tifa. These genes are predominantly associated with inflammatory injury, acute-phase activation, neutrophil recruitment, cell death, fibrosis, and hemostatic remodeling. ^19,21–24^

Among the downregulated RNA-seq and proteomics features, few were associated with recovery, and 11 were linked to injury. Recovery-associated downregulated markers included Serpina6 and Scd1 in certain injury contexts, while Pdk3 may reflect a shift away from stressed metabolic states, although these findings are less definitive. Injury-associated downregulated genes included Acaa1b, Car3, Ces1d/e/f, Hsd3b5, Inmt, Mid1ip1, Nudt7, Pdk3, Pklr, Scd1, Slco1a1, Sult2a8, Thrsp, and Ugt2b1. Collectively, these changes are consistent with the suppression of mature hepatic metabolic functions, including lipid processing and detoxification during liver injury. ^24–26^

Hub genes/proteins govern the hepatic response to injury, inflammation, and neoplastic transformation. At the apex of this regulatory hierarchy are CDKN1A and FOS. CDKN1A enforces cell cycle arrest and senescence, whereas FOS, a core component of the AP-1 transcription factor, activates gene expression cascades that drive proliferation and inflammatory responses. ^27,28^ The inflammatory and injury-signaling representers are S100A9, LCN2, and ITGB2, which are potent pro-inflammatory mediators and adhesion molecules during liver IRI. S100A9 is a key regulator of macrophage NLRP3 inflammasome activation via TLR2/ATF4 signaling in fatty liver IR. ^22^ LCN2 is highly induced after IRI to regulate iron traffic, whereas under high-fat diet conditions, elevated LCN2 may contribute to the progression of fibrosis. ^29^

Cellular defense and stress-response genes contribute to hepatoprotection. HMOX1, which encodes heme oxygenase-1, and HPX provide potent antioxidant protection, while the asparagine-producing enzyme ASNS dampens hepatocellular death. ^30–32^ IL1RN is a critical anti-inflammatory protein that regulates immune responses by blocking IL-1 receptors and protecting against liver IRI. ^33,34^ The tissue remodeling genes MMP9 and A2M modulate the extracellular environment through opposing proteolytic functions, with MMP9 facilitating matrix degradation and cell migration, while A2M inhibits protease activity. ^35^ APOA4, THBS1, and LTF have been implicated in the regulation of hepatic lipid metabolism and hepatic steatosis, thereby reducing hepatic lipid accumulation. ^36–39^ Overall, integrated multi-omics analysis revealed potential therapeutic targets and biomarkers for the diagnosis and management models. ^40^ APCS/PTX2 has emerged as a hepatic fibrosis inhibitor that prevents the recruitment of myofibroblasts, whereas CXCL14 promotes their migration. ^41,42^ MACRO expression in liver macrophages plays a key role in liver regeneration. ^43^ Overall, integrated multi-omics analysis revealed potential therapeutic targets and biomarkers for the diagnosis and management of LT-induced liver injury. Many of these identified features have been individually characterized in previous studies, supporting the biological relevance of our multi-omics findings, whereas others remain poorly characterized in the context of liver injury and may represent novel therapeutic targets or biomarkers for the diagnosis and management of LT-induced liver injury.

There is increasing awareness of the role of lipids and metabolites in transplantation. Studies on liver graft recovery have implicated alterations in glycerolipids (TGs and DGs) and glycerophospholipids (PEs, PCs, and PAs) as key indicators of graft quality, predictors of early allograft dysfunction, and central players in IRI. ^44^ In this study, nearly all the downregulated lipids in the liver graft belonged to these lipid groups, except for Cer(t18:1(6OH)/19:0(2OH)). Ceramides are bioactive sphingolipids involved in multiple cellular stress responses, including growth inhibition, apoptosis, senescence, and autophagy. ^45^ This downregulation is an adaptive response that limits excessive fatty acid oxidation (FAO), ROS generation, and lipid peroxidation. Consistent with this possibility, studies have shown that transplanted livers from PPARα-null mice suffer milder hepatocellular damage than those from wild-type mice, accompanied by decreased levels of lipid peroxides. ^46^ Important metabolites include taurocholic and taurallocholic acids, which are taurine-conjugated bile acids that are reportedly elevated after LT. ^47^ Following human LT, bile salt secretion recovers more rapidly than phospholipid secretion, resulting in a reduced phospholipid-to-bile acid ratio and potentially cytotoxic bile. ^48^ A similar low phospholipid-to-bile acid ratio was observed in the present study. Importantly, our integrated analysis also identified interesting correlations between lipids/metabolites and genes/proteins. These cross-omics associations provide potential mechanistic links between metabolic alterations and molecular pathways involved in graft injury and recovery and offer specific candidates for further experimental validation.

Targeted lipidomic analysis revealed a significant and coordinated upregulation of specific pro-inflammatory and pro-resolving metabolites after LT. TXB2, a stable metabolite of the potent platelet aggregator and vasoconstrictor Thromboxane A2, was markedly increased. TXB2, a stable metabolite of the potent platelet aggregator and vasoconstrictor Thromboxane A2, was markedly increased. The increase of TXB2 and PGF2α, which are associated with vasoconstriction, smooth muscle contraction and inflammation, may reflect liver graft vascular endothelial dysfunction and microcirculatory disturbances. ^49^ The inflammatory response was further supported by the rise in leukotriene LTC4 and5S-HETE, consistent with activation of the 5-lipoxygenase pathway during hepatic IRI. ^50^ In addition, increased 12S-HHTrE indicates broader activation of arachidonic acid metabolism. The ALOX12–12-HETE– GPR31signaling axis has been identified as key determinant of the hepatic IR process, further confirming that IRI is a critical factor to graft injury after LT. ^44^

In parallel with these pro-inflammatory changes, several pro-resolving mediators were also elevated, suggesting activation of endogenous mechanisms that counteract inflammation and promote tissue repair. The upregulation of LXA4 and LXB4, lipoxins known for their potent role in “stopping” neutrophil infiltration and promoting non-phlogistic phagocytosis by macrophages, indicates an early activation of resolution programs. ^51^ This response was accompanied by increased 11R-HEPE, a marker of the E-series resolving pathway, and notably, MCTR1 (Maresin Conjugate in Tissue Regeneration 1). MCTRs are recently identified, maresin-derived metabolites with potent pro-repair functions, including the promotion of macrophage phagocytosis and tissue regeneration. ^52^ The concurrent elevation of pro-resolving mediators alongside pro-inflammatory signals at 24h suggests that active inflammatory injury and endogenous resolution responses occur simultaneously during the early post-transplant period, although temporal profiling and functional validation are required to definitively establish the kinetics and causality of these responses. These findings also raise the possibility that specialized pro-resolving mediators may represent therapeutic targets for limiting IRI and promoting graft recovery after LT.

Cytokines play a crucial role in the inflammatory response following LT and are susceptible to degradation; therefore, they were specifically analyzed using a membrane-based cytokine array kit. Liver grafts showed increased TNF, a strong innate immune mediator, and a set of chemokines, including Ccl3, Cxcl1, Cxcl10, and Cxcl13. ^53^ This coordinated inflammatory response is classically responsible for the rapid recruitment and activation of neutrophils, monocytes, and lymphocytes, contributing to the early immune response to IRI. Interestingly, Havcr1 (KIM-1), a phosphatidylserine receptor typically associated with renal tubular injury, was also increased, suggesting that it may reflect epithelial injury or inflammatory responses in the liver graft. Simultaneously, the elevation of Serpine1 indicates a disruption of the fibrinolytic system, promoting a pro-thrombotic state that can exacerbate microcirculatory failure. ^54^ This is intensified by the increase in Eng (endoglin) and Dlk1, both of which are implicated in TGF-β signaling and the activation of hepatic stellate cells, pointing to the very early initiation of pro-fibrotic pathways that may set the stage for later complications if not resolved. ^55^

Countering these damaging signals, the co-expression of several regulatory and reparative molecules suggests an intrinsic attempt to restore homeostasis in the liver graft. Increased Il27 and Il13 indicate the activation of immunomodulatory signals that can dampen Th1 pro-inflammatory responses. ^56,57^ The upregulation of growth and angiogenic factors, such as Egf and Vegfa, is critical for initiating hepatocyte regeneration and restoring sinusoidal vascular integrity, respectively. ^58^ Furthermore, increased Ptx3, which facilitates the clearance of dead cells, and Tnfrsf11b (osteoprotegerin), which can exert anti-apoptotic effects, highlights the activation of cytoprotective responses. ^59,60^ The dynamic balance between pro-inflammatory and protective signals may be an important determinant of early graft recovery and subsequent outcomes.

Several limitations should be considered when interpreting the findings of this study. First, although the use of healthy syngeneic donor-recipient pairs allowed us to specifically investigate the impact of IRI, this model does not fully recapitulate the clinical complexity of LT, including variations in donor liver condition, genetic differences between donors and recipients, immunosuppression, and recipient comorbidities. Second, analysis at a single 24-hour time point captures the acute phase but does not define the temporal evolution of the molecular responses or identify earlier events. Third, sex differences in immune responses and IRI are well documented. Future studies should include both male and female animals to determine whether the identified molecular responses are sex dependent. Finally, the sample sizes of the individual omics analyses were modest, and the key molecular signatures identified here will require validation in larger cohorts in future studies.

In summary, our integrated transcriptomic, proteomic, lipidomic, and metabolomic analyses provide a comprehensive view of the liver graft’s early reaction to transplantation stress. Collectively, these findings demonstrate that early graft responses are not dictated by a single pathway but instead reflect the balance between opposing molecular programs of injury and recovery. The predominance of inflammatory and tissue injury responses, accompanied by widespread metabolic suppression despite the initiation of reparative programs, highlights the critical impact of IRI following LT. These findings emphasize the potential value of therapeutic strategies that not only suppress injurious pathways but also enhance endogenous mechanisms of resolution and repair. Future studies integrating graft multi-omics signatures with circulating blood profiles may help identify clinically accessible biomarkers, clarify mechanisms of graft injury and recovery, and facilitate translation of these findings to human LT. Cross-species multi-omics studies will be particularly valuable for identifying conserved molecular signatures with clinical relevance to human LT.

## Data availability

The data supporting the findings of this study are available within the article and its supplementary materials. Additional data are available from the corresponding authors upon reasonable request.

## Acknowledgements

We acknowledge the contribution of the USF Heart Institute Lipidomic Core Facility for targeted lipidomic and the Mass Spectrometry Facility at the University of Delaware for proteomics. Untargeted lipidomic and metabolomic were performed at the Mass Spectrometry Research and Education Center (MSREC) of the University of Florida funded by NIH S10 OD021758-01A1 and S10 OD030250-01A1.

## Use of artificial intelligence (AI) tools statement

Subscribed version of Paperpal AI tool was used check for the grammar, spellings, plagiarism and AI detection in the manuscript after preparation.

## Contribution

AR contributed to the project’s planning, execution, data analysis, and manuscript preparation. QZ performed LT surgeries. MT participated in the planning, execution, and sample collection phases. Laboratory experiments were performed by CP and CE. JD offered expertise in bioinformatics, while LF provided insights into liver pathology. VS, KD and RL helped with data interpretation and manuscript revisions. LW supervised the entire project, including planning, co-ordination, data interpretation, and manuscript revisions.

