## Supplement Figs for "Integrated Multi-Omics Reveals the Early Molecular Interplay Between Injury and Repair Following Liver Transplantation"

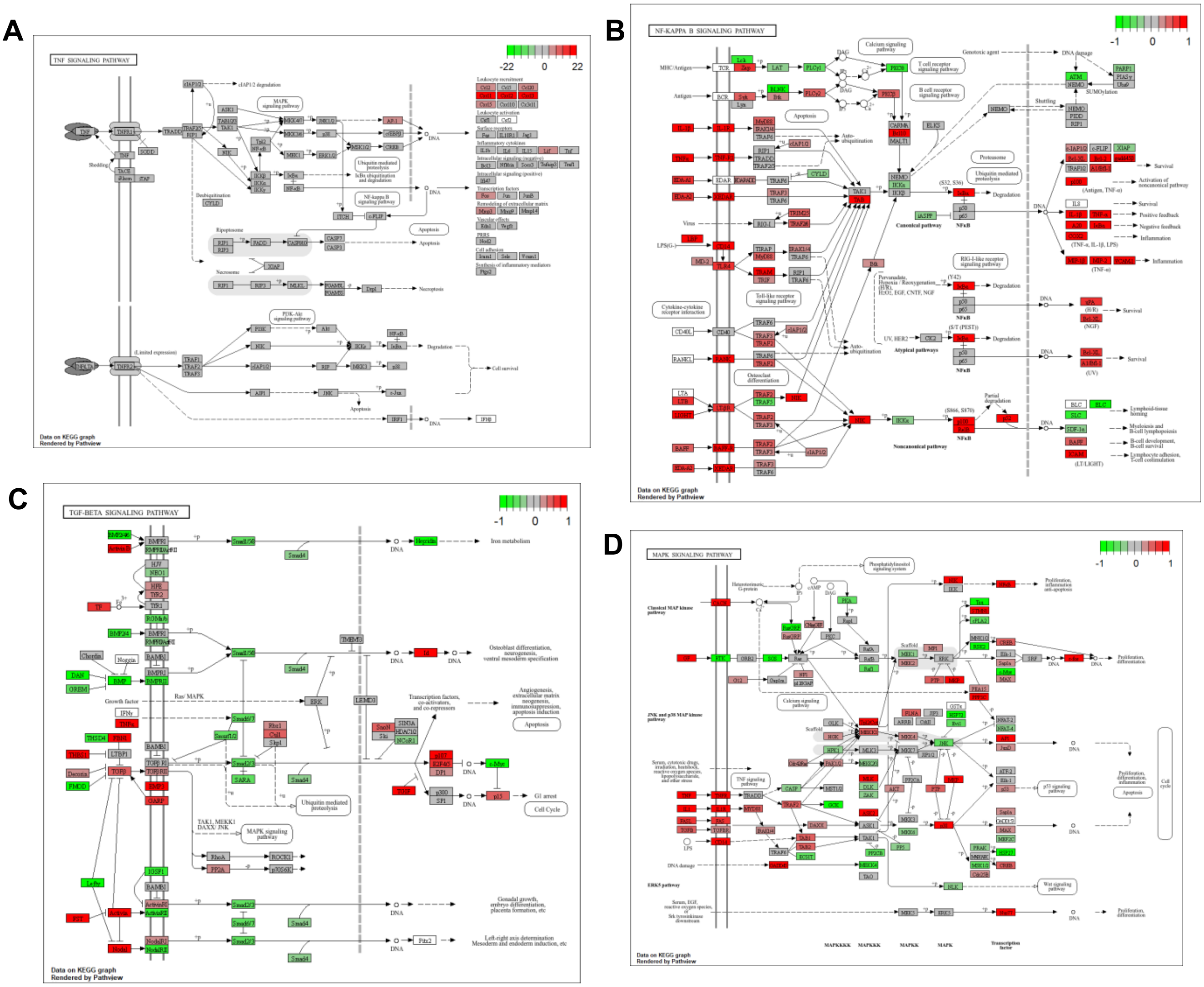


**Supplement Fig. 1:** Log2 fold-change values from RNA-seq differential expression analysis (OLT vs. Sham) were overlaid onto KEGG reference pathway diagrams using Pathview in R. (A) TNF signaling pathway (mmu04668). (B) NF-κB signaling pathway (mmu04064). (C) TGF-β signaling pathway (mmu04350). (D) MAPK signaling pathway (mmu04010).

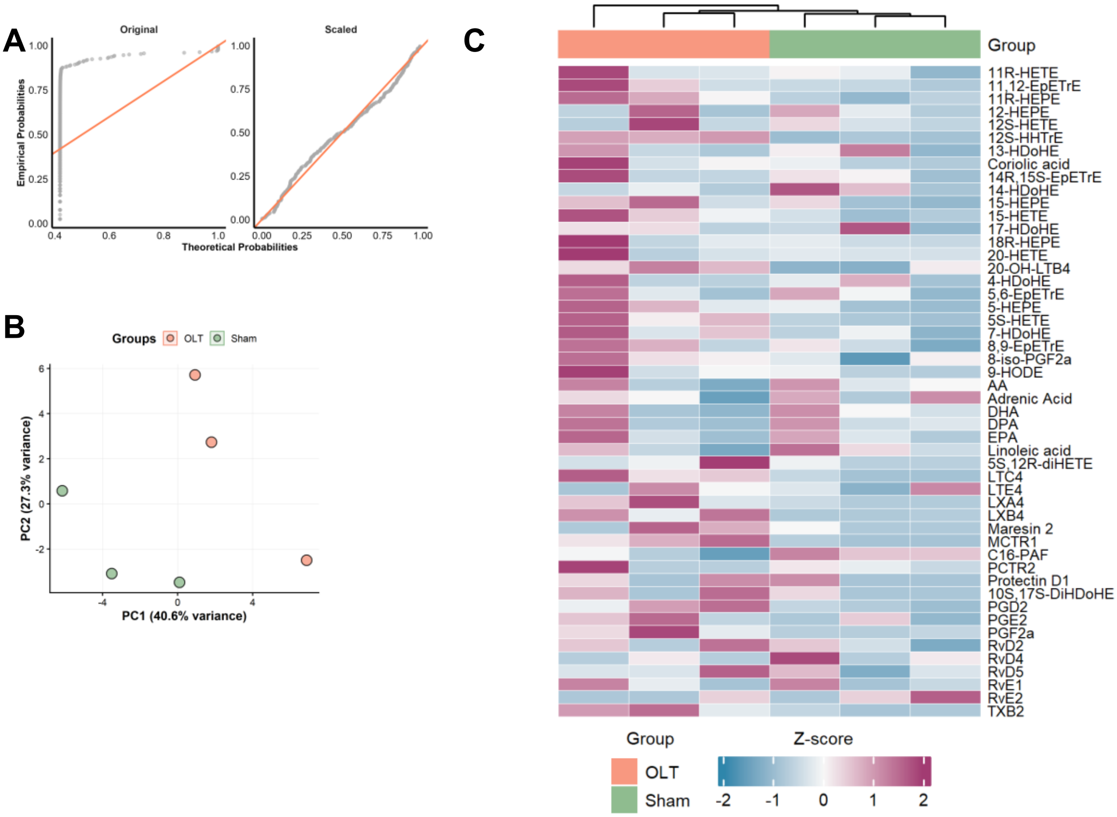



**Supplement Fig. 2:** Quantitative LC-MS/MS targeted lipid analysis of orthotropic liver transplantation (OLT) compared to sham. Q-Q plot showing normality after the data transformation (A) . PC1 and PC2 plots showing the OLT and Sham sample clusters (B). Heatmap of all the significant lipid mediators (C). The quantity of lipid mediators was expressed as pg/50 mg of tissue and statistically analyzed using the Limma package in R (n=3 per group).

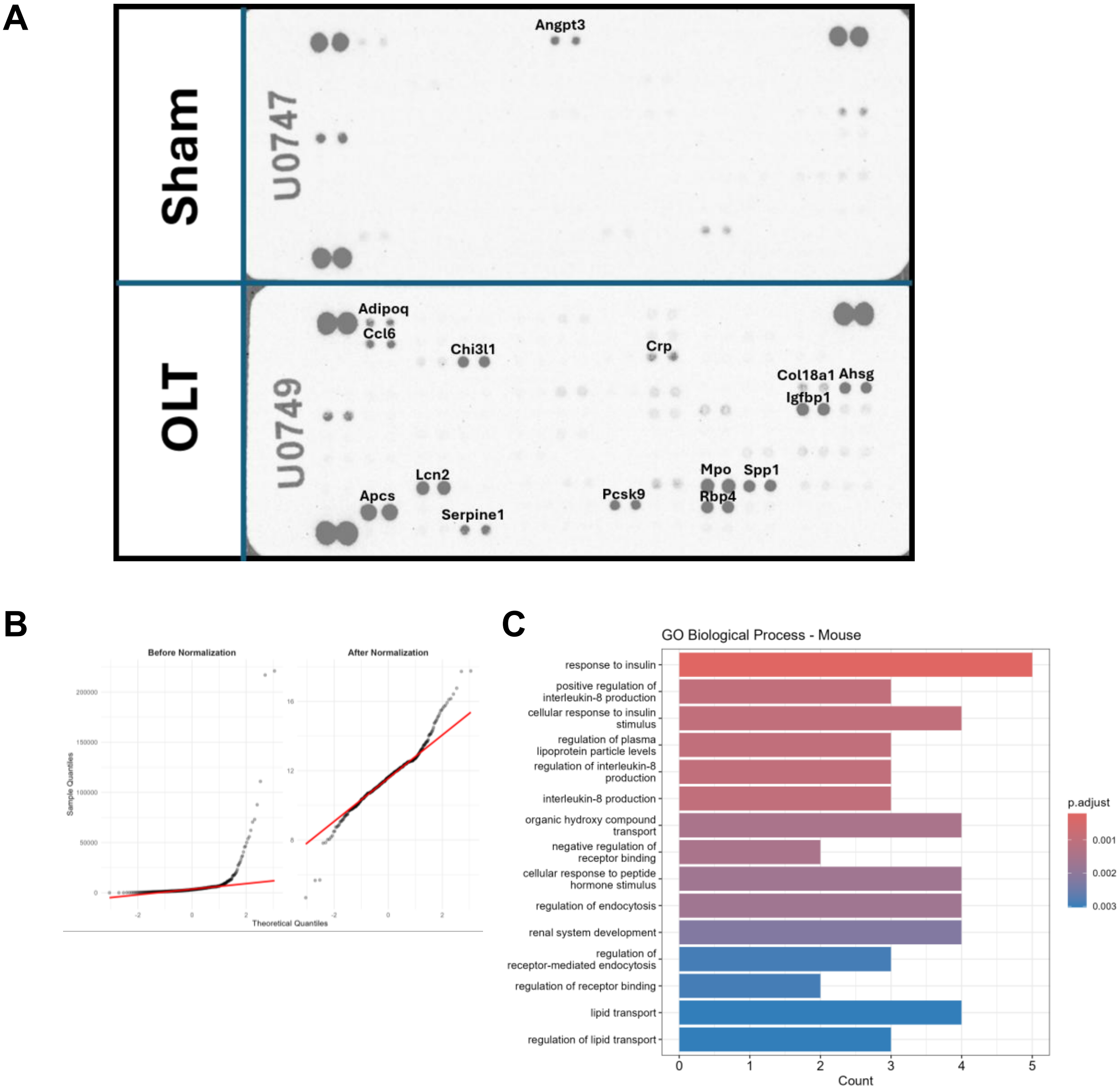



**Supplement Fig. 3:** Cytokine array analysis of orthotopic liver transplantation (OLT) compared with sham. Representative membranes from the cytokine array experiment showing top up and down regulated cytokines (A). Q-Q plot showing the data normality after transformation (B). GO pathway analysis results (C). The data were statistically analyzed using the Limma package in R (n=2 /group).
